# Online integration of associatively activated medial temporal lobe representations supports mediated conditioning in humans

**DOI:** 10.64898/2026.12.20.775564

**Authors:** Xiaolin Qiao, Lauren Wolters, Jared G. Newell, Liam P. McMahon, Aapo Nummenmaa, James D. Howard

## Abstract

Adaptive decision-making requires integrating current information with past experience. One proposed mechanism, online integration, involves prospectively linking associatively activated representations with salient events. While rodent studies implicate the medial temporal lobe in online integration of mental representations with aversive events, corresponding neural evidence for this mechanism in humans remains limited. We addressed this gap using a representation-mediated learning task combined with fMRI. Participants learned associations between visual cues and food odors, followed by pairing of one cue with an aversive noise. Participants demonstrated selective devaluation of the odor associated with the aversively conditioned cue. Decoding analysis revealed reactivation of odor representation in the parahippocampal gyrus (PHG) during aversive conditioning. Importantly, PHG–amygdala functional connectivity correlated with odor devaluation, suggesting a mechanism by which the retrieved odor representation acquired an aversive association. These findings provide evidence for an inference-based mechanism that can prospectively influence later decision making without necessitating direct experience.

## Introduction

Decisions are often made by incorporating observable information with previous experiences and associations. For example, when choosing between pizza and sushi for food delivery, one might consider both the current rating of each option (i.e., a measure of observable value) and recent experience dining at each option’s restaurant. If one recently had such a negative customer service experience at the pizza restaurant that they left without eating, they might reasonably opt for sushi instead, even if the incident was not related to the actual food on offer. A critical aspect of this process is that it does not require direct association between the current option and the previous incident. One can adaptively integrate the prior learning into the decision process to make an optimal choice using inference-based mechanisms (Barron et al., 2020; Gostolupce et al., 2022; Honey & Dwyer, 2022).

In learning theory, the ability to integrate prior associations with current decisions has been described by two main mechanisms: chaining and online integration (Holmes, Wong, et al., 2022; Schlichting & Preston, 2015; Shohamy & Daw, 2015). The chaining account proposes that learned associations are retrieved at the time of decision making and integrated with current options to make a choice (Rizley & Rescorla, 1972; Sadacca et al., 2018; Sharpe et al., 2017; Wang, Schoenbaum, et al., 2020). Using the previous example, when considering the pizza option one could retrieve the memory of the pizza restaurant and the bad service experience and choose accordingly. In contrast, the online integration account proposes that associations are integrated at the time of a salient event, prior to later decision making (Holland, 1981; Shohamy & Wagner, 2008; Wimmer & Shohamy, 2012). By this account, the negative experience at the pizza restaurant may incidentally associate with other related representations such as pizza itself at the time of the event, thus affecting later choices involving pizza.

Investigations into memory integration mechanisms in humans and animals have made frequent use of the sensory preconditioning experimental paradigm (Brogden, 1939, 1947). In a typical implementation of this paradigm, associations are first learned between two innocuous stimuli (S2-S1), and in a subsequent phase one stimulus is paired with a salient unconditioned stimulus (US) such as a shock (S1-US). Finally, conditioned responses to S2 are probed to test whether the S1-US association integrates with S2. Many studies have observed conditioned responses to S2 using this paradigm, and the standard interpretation is that at probe an associative chain of S2-S1-US is retrieved to generate the response (Hall, 1996; Jones et al., 2012; Sadacca et al., 2018; Sharpe et al., 2017; Wang, Schoenbaum, et al., 2020). This account is further supported by studies showing that the temporal and spatial relationship of S2-S1 is preserved when S2 is tested (Barnet et al., 1997; Blaisdell & Cook, 2005; Polack et al., 2013), and that extinction of S1-US eliminates the preconditioned response of S2 (Archer & Sjödén, 1982; Molet et al., 2012; Rizley & Rescorla, 1972).

By contrast, there is relatively scant evidence for the neural mechanisms supporting online integration. Recent studies in rodents have demonstrated that medial temporal lobe (MTL) structures such as the perirhinal cortex and amygdala are necessary for memory integration to occur in the S1-US phase of sensory preconditioning (Holmes et al., 2013; Wong et al., 2019, 2025). Human neuroimaging studies suggest that activity in the hippocampus and other MTL regions during S1-US learning is correlated with the preconditioned response, and the reactivation of S2 category during S1-US learning predicts faster decision making that resembles online integration (Nicholas et al., 2025; Wimmer & Shohamy, 2012; Zeithamova et al., 2012; Zeithamova & Preston, 2010). However, to our knowledge no human study has shown direct evidence for online integration in humans by demonstrating that the stimulus-specific neural signature of initial learning is reactivated during the second learning phase, nor linked such reactivation to representation-mediated conditioning with the salient event. Moreover, prior evidence for online integration in humans has been mostly restricted to either the neutral or appetitive reward domain (Nicholas et al., 2025; Wimmer & Shohamy, 2012; Zeithamova et al., 2012; Zeithamova & Preston, 2010). We extend this line of investigation here by testing whether online integration occurs in the context of an aversive salient event.

Here we investigate the neural basis of online integration using a representation-mediated learning (RML) task that closely resembles sensory preconditioning (Holland, 1981, 1998). However, in the RML task the temporal order of the first phase of learning is flipped relatively to the typical sensory preconditioning paradigm, i.e. S1→S2 instead of S2→S1 The second phase involves S1-US learning, and because S1 precedes S2 in initial learning, it is more likely to evoke it’s previously associated outcome according to the temporal fidelity of the initial learning (Holland, 1981; Ward-Robinson & Hall, 1996), and thus in principle promote the likelihood of online integration. We have recently developed a version of the RML task for humans that closely resembles the typical implementation in rodents, and found behavioral and physiological evidence for representation-mediated conditioning consistent with the online integration interpretation (Qiao et al., 2023). The primary goal of the present study was to adapt this paradigm further for use in conjunction with functional magnetic resonance imaging (fMRI) to test the hypothesis that associatively activated neural representations can be detected at the time of a salient learning event and are linked to the event in a way that explains later learning and decision making. Such a process would constitute novel neural evidence for an online integration mechanism in humans.

In our task participants first learned Pavlovian associations between abstract visual symbols and appetitive food odors, and then in a subsequent task phase one of the symbols was paired with an aversive noise. Both of these learning phases were conducted while participants underwent fMRI, and symbol and odor pleasantness ratings were acquired immediately before and after the aversive conditioning phase. This design enabled us to assess whether an association is made between the aversive noise and the odor previously paired with the directly conditioned symbol, even though the odor is never physically present in conjunction with the noise. Behaviorally, such a finding is indicative of an inference-based association formed between odor and noise. Using fMRI data, we can specifically test whether a neural signature of the associated odor is reactivated during aversive conditioning and integrated with the aversive noise. In other words, we can test whether a neural representation of the previously paired odor is detectable in patterns of fMRI activity, and if so further investigate whether that representation is linked to substrates known to be involved in aversive learning.

## Results

In this experiment four abstract visual symbols served as cues, and appetitive food odors served as outcomes (**Fig. 1A**). For each participant (*N* = 30), two odors were selected from a panel of eight based on initial pleasantness ratings, such that they were rated as more pleasant than neutral and as equal in pleasantness as possible (**Fig. 1A**). In the first half of the appetitive conditioning phase, two of the cues (Set I, A & B) were paired deterministically with the two odors. In the second half of appetitive conditioning the other two cues (Set II, C & D) were paired with the same two odors. The appetitive conditioning phase was followed by an aversive conditioning phase in which cue C from Set II was occasionally paired with a loud white noise burst while the other Set II cue D was never paired with the noise (**Fig. 1B**). Here we designate the odor paired with the cue C that is eventually paired with the aversive noise as “O+”, and the odor paired with the cue D that is not paired with the noise as “O-” (**Fig. 1B**). The unique Set I and Set II cues were included to facilitate a cross-cue fMRI pattern decoding analysis that was not confounded by cue identity (see Methods and below). Paired t-tests confirmed that O+ and O- were not significantly different in pleasantness based on initial ratings used for selection (*t_29_*= 0.50, *p* = 0.62, **Fig. 1C**), intensity (*t*_29_ = 1.66, *p* = 0.11, **Fig. 1D**), or familiarity (*t*(29) = -0.68, *p* = 0.50). It is therefore unlikely that basic perceptual or hedonic differences between the selected food odors confounded subsequent analyses.

**Figure 1.**
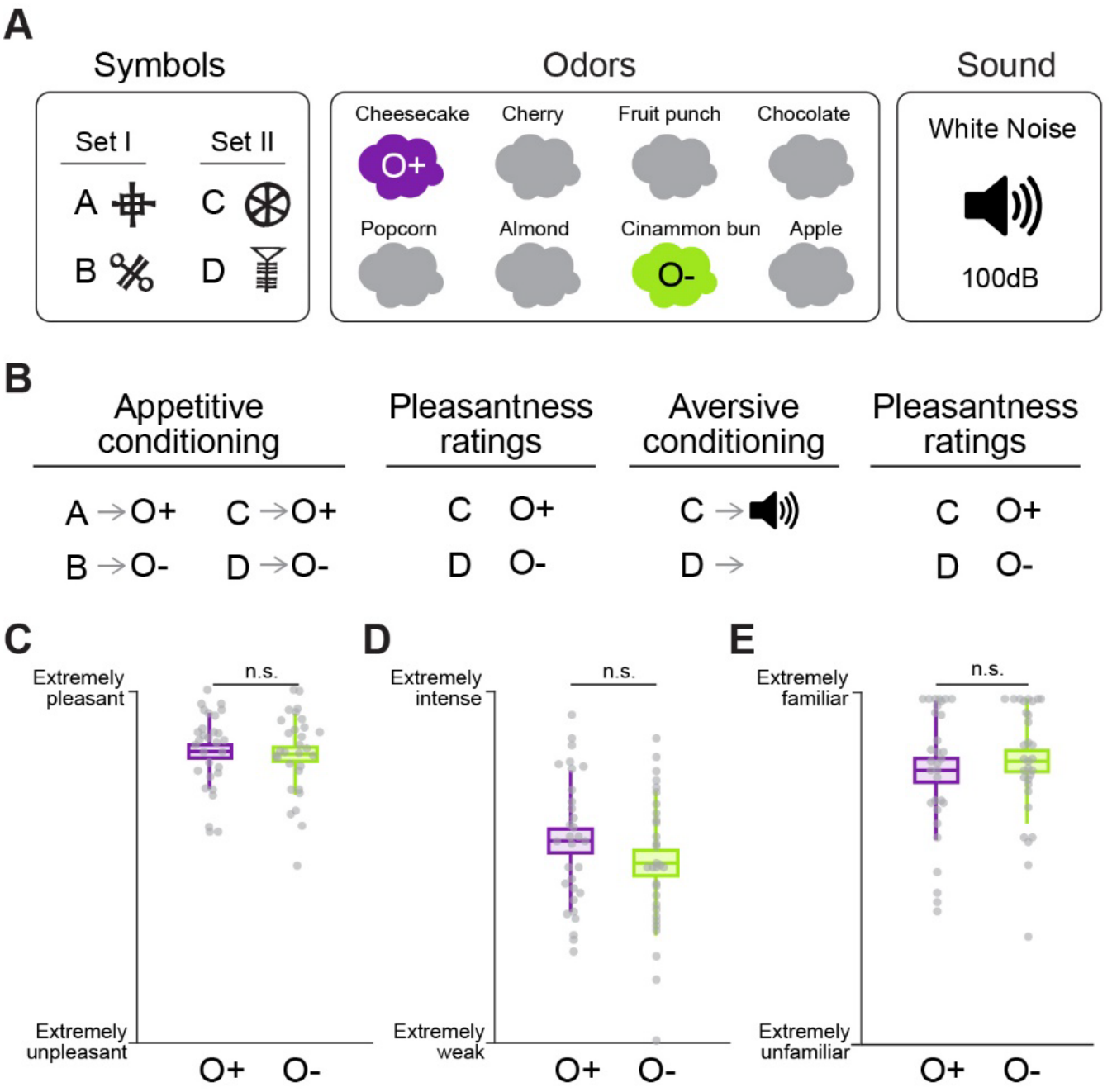
Experiment design and baseline odor ratings. **(A)** Left: example of two independent sets of visual symbols used as cues in the representation mediated learning task. Cues were randomly selected for each participant from a set of 16. Middle: example of two food odors selected based on initial pleasantness ratings. Odors were selected to be matched as closely in pleasantness as possible. The odor paired with the cue that is eventually paired with the aversive noise is designated as “O+” and the odor paired with the cue that is not paired with the noise as “O-”. Right: an aversive white noise presented at approximately 100 dB was used as an unconditioned stimulus in the aversive conditioning session. **(B)** The representation-mediated learning paradigm begins with appetitive conditioning involving visual cues paired with food odors. Odor and cue pleasantness ratings are acquired immediately before and after one cue is paired with the white noise in the aversive conditioning phase. Across participants, the selected odors did not significantly differ in rated pleasantness **(C)**, intensity **(D)**, or familiarity **(E)**. In **C-E** the extent of the boxes depict standard error of the mean, error bars depict standard deviation, and gray circles depict individual participants.

Each half of the appetitive conditioning phase consisted of four blocks of 16 trials each. On each trial a visual cue was presented, followed by an outcome prediction response and then delivery of the paired odor outcome (**Fig. 2A**). In general, participants made highly accurate prediction responses in the last two blocks for each cue set (mean response accuracy ± *SEM* for Set I = 96.0% ± 0.010; Set II = 96.0% ± 0.012)(**Fig. 2B**). A two-way repeated measures ANOVA revealed no main effect of cue set (*F*_1.29_ = 0.014, *p* = 0.91) or specific cue (*F*_1,29_ = 3.43, *p* = 0.074) on prediction accuracy in the last two blocks. Moreover, post hoc comparisons revealed no difference between cue A and B in Set I (*t*_29_ = 0.90, *p* = 0.37) and no difference between cue C and D in Set II (*t*_29_ = 1.61, *p* = 0.12). Associations between cues and odors were thus well-learned.

**Figure 2.**
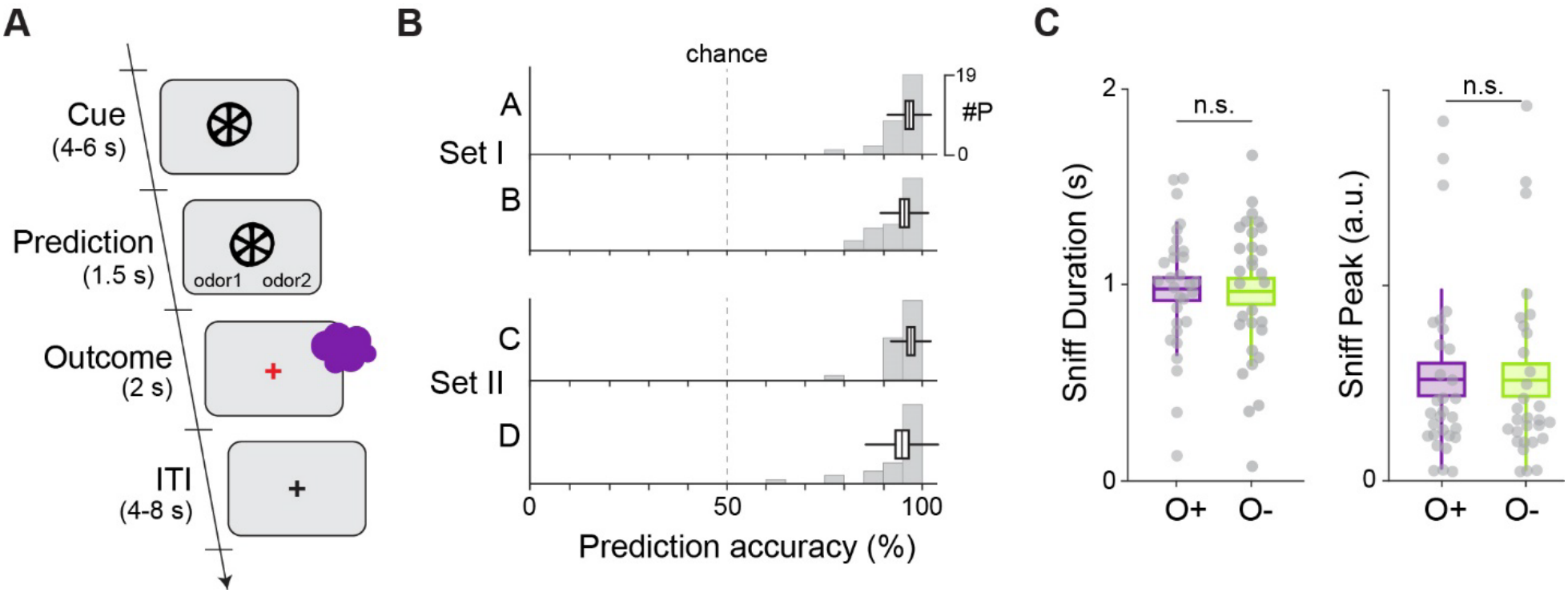
Appetitive conditioning behavior. **(A)** On each trial of the appetitive conditioning task a visual cue was first presented, followed by an outcome prediction response and then the deterministically paired odor. There was a variable intertrial interval (ITI) between trials. **(B)** Histograms show average prediction accuracy in the last two blocks of conditioning for each individual cue in 5% accuracy bins (#P = number of participants). Extent of boxes depicts standard error of the mean, error bars depict standard deviation. **(C)** There was no difference between O+ and O- in sniff duration (left) or sniff peak amplitude (right). Extent of boxes depicts standard error of the mean, error bars depict standard deviation, gray circles depict individual participants.

To rule out any potential differences in odor sampling between the odors in this task we conducted an analysis of sniff amplitude and sniff duration from the respiratory signal acquired throughout the experiment (**Fig. 2C**). We observed no difference between O+ and O- in either measure (sniff peak: *t*_29_ = 0.17, *p* = 0.87; sniff duration: *t*_29_ = 0.38, *p* = 0.71), confirming that participants applied roughly equal sized sniffs to the odors.

In the aversive conditioning phase cue C was occasionally paired with a loud white noise burst (**Fig. 3A**). We tested for acquisition of a directly observed aversive association between cue C and the noise by analyzing cue pleasantness ratings acquired immediately before and after the aversive conditioning session. A two-way repeated measures ANOVA with time (pre vs. post) and condition (cue C vs. cue D) as factors revealed a main effect of time, *F*_1,29_ = 20.99, *p* < 0.001, and condition, *F*_1,29_ = 12.89, *p* = 0.001, and a time-by-condition interaction, *F*_1,29_ = 35.73, *p* < 0.001 (**Fig. 3B**, left). Post hoc tests demonstrate a significant decrease in pleasantness for cue C (*t*_29_= 6.32, *p* < 0.001), and no change in pleasantness for cue D (*t*_29_ = -0.23, *p* = 0.82). The cue paired with the noise was thus effectively and selectively devalued in terms of rated pleasantness.

**Figure 3.**
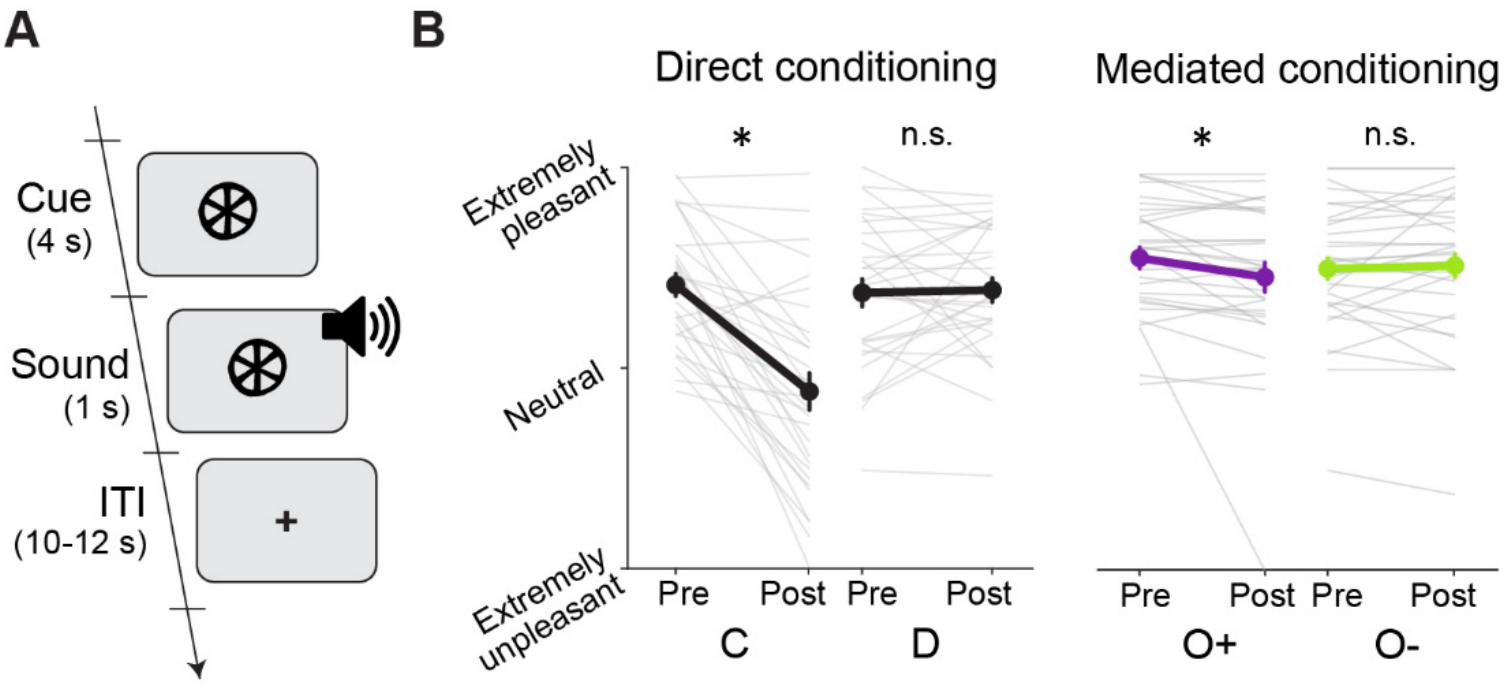
Aversive conditioning behavior. **(A)** On each trial of the aversive conditioning task a visual cue was first presented for 4 seconds. Half of the trials of one cue co-terminated with 1 second of 100 dB white noise. There was a variable intertrial interval (ITI) between cue presentations. **(B)** Left: The cue C paired with the white noise was rated as significantly decreased in pleasantness from pre- to post-aversive conditioning. There was no change for cue D, which was never paired with the noise. Right: The odor (O+) previously paired with cue C was also rated as significantly decreased in pleasantness from pre- to post-aversive conditioning, and there was no change in pleasantness for the odor (O-) previously paired with cue D. Error bars depict standard error of the mean, gray lines depict individual participants. * = *p* < 0.05 in a paired t-test. “n.s.” = not significant.

Having established a direct conditioning effect driven ostensibly by pairing the cue with the noise, we next tested for a mediated conditioning effect for the odor previously paired with the directly conditioned cue. For this we conducted a two-way ANOVA on odor pleasantness ratings acquired immediately before and after the aversive conditioning session, which indicated no main effect of time (i.e., Pre vs. Post: *F*_1,29_ = 1.66, *p* = 0.21) or condition (i.e., O+ vs. O-: *F*_1,29_ = 0.12, *p* = 0.73). We did, however, observe a significant time-by-condition interaction (*F*_1,29_ = 6.86, *p* = 0.014), and post hoc t-tests demonstrated a significant decrease in pleasantness for O+ (*t*_29_ = 2.14, *p* = 0.04) and no change for O- (*t*_29_ = -0.51, *p* = 0.61). We thus replicated the main behavioral finding from our previous study using a similar mediated conditioning paradigm (Qiao et al., 2023) by showing that the odor (O+) forms a negative association with the noise even though it is never delivered during the aversive conditioning session.

In principle, the observed behavioral mediated-conditioning effect could result from either a chaining process taking place at the time the post-conditioning pleasantness ratings are made, or an online integration process taking place at the time of conditioning itself (or a combination of both). Evidence for online integration would take the form of a cue-evoked representation of the associated odor during aversive conditioning. To test for this possibility, we conducted a searchlight-based multivoxel pattern analysis restricted to the ventral prefrontal cortex and medial temporal lobe (**Fig. 4A**), comprising regions broadly involved in cue-outcome learning (Bradfield et al., 2015; Howard et al., 2020; Howard & Kahnt, 2017; Shohamy & Wagner, 2008; Wimmer & Shohamy, 2012; Wong et al., 2025; Zeithamova & Preston, 2010). We first sought to identify regions representing cue-evoked odor expectations in the appetitive conditioning task, and then tested for reactivation of these representations in the aversive conditioning phase.

**Figure 4.**
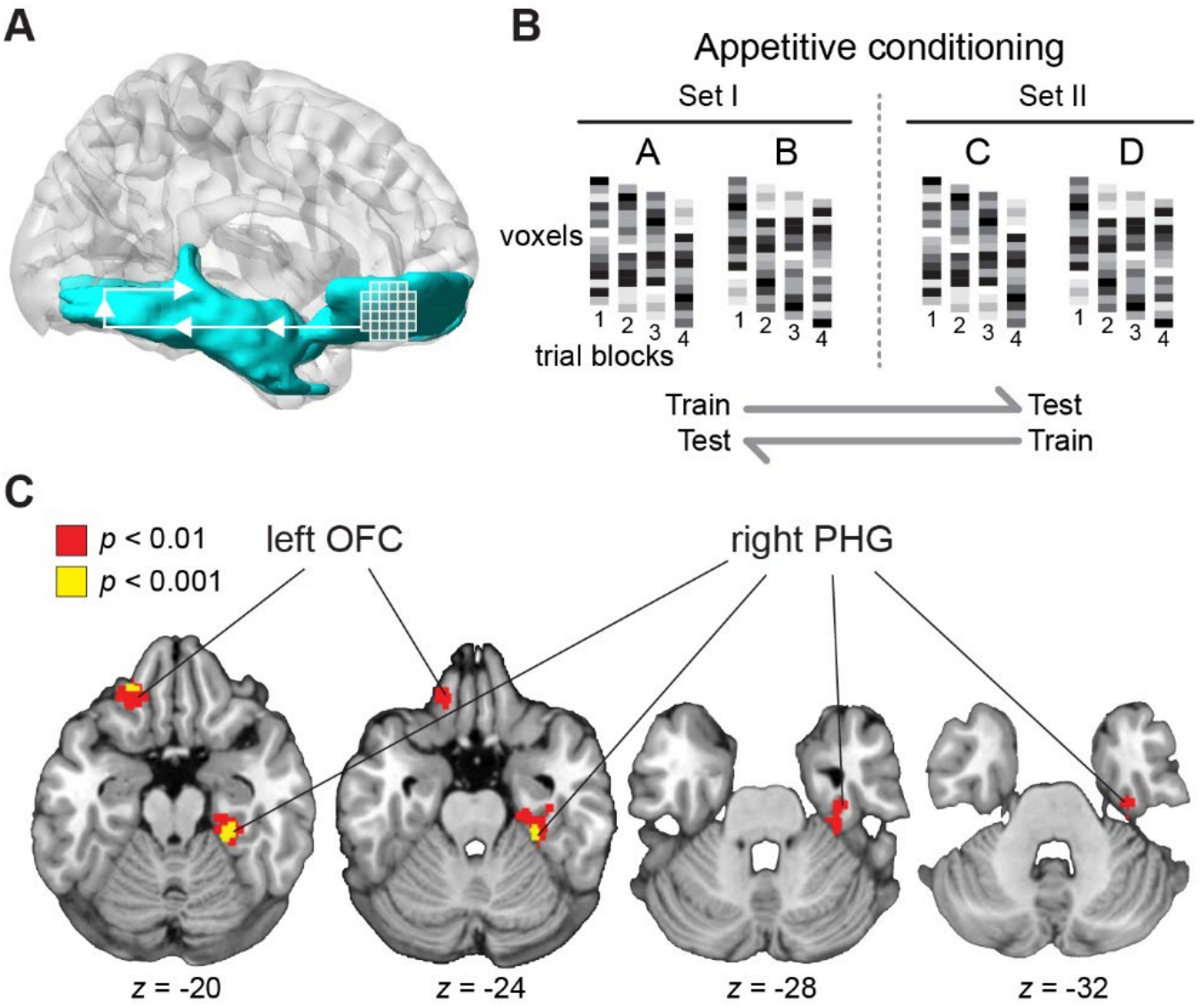
Pattern-based decoding of expected outcome in OFC and PHG. **(A)** The searchlight sphere (white grid not shown to scale here, actual radius 5 voxels) was moved to each voxel location in the region of interest mask (cyan). The pattern decoding procedure was conducted at each location, resulting in a brain map of within-mask decoder accuracies. **(B)** The linear SVM classifier was trained on patterns of fMRI activity corresponding to the two specific Set I cue-evoked responses for each of the four trial blocks and then tested on Set II cue-evoke responses (and vice versa). Activity patterns are depicted here as vectorized gray-scale responses. **(C)** Regions of left OFC and right PHG showing significant above-chance decoding of expected outcome identity are depicted at *p* < 0.01 (red) and *p* < 0.001 (yellow) thresholds, uncorrected for multiple comparisons for display.

In each iteration of the searchlight process we conducted a linear support vector machine (SVM) decoding analysis using Set I cue-evoked patterns of activity as the training set and Set II patterns as the test set, and vice versa (**Fig. 4B**). Training and testing across cue sets ensures that any resulting above-chance decoder accuracy reflects information about the associated odor rather than visual cue identity (Howard et al., 2015). This process resulted in subject-level voxel-wise maps of decoder accuracies in our region of interest, which were then submitted to group-level testing against chance accuracy. We observed significant above chance decoding of odor associations in the left orbitofrontal cortex (OFC, *x* = -20, *y* = 40, *z* = - 22, *t*_29_ = 3.69, *p_SVC_* = 0.035) and right parahippocampal gyrus (PHG, *x* = 28, *y* = -32, *z* = -22, *t*_29_ = 5.18, *p_SVC_* = 0.003)(**Fig. 4C**).

To test for reactivation of these cue-evoked outcome representations during aversive conditioning we conducted a similar pattern-based decoding analysis, this time training the classifier on Set I patterns evoked during the appetitive conditioning phase and testing the classifier on Set II patterns evoked during the aversive conditioning phase (**Fig. 5A**). Because there were no odors delivered during aversive conditioning, and odors were explicitly not expected to be delivered based on task instructions, we adopted a relatively unconstrained approach to this analysis by calculating decoder accuracy at individual time bins following cue delivery using finite impulse response (FIR) modeling of cue-evoked neural responses (see Methods). Moreover, we specifically tested for areas that coincide spatially with the OFC or PHG regions identified in the appetitive conditioning decoding analysis (see **Fig. 4**), as this would constitute evidence for reactivation of those representations. With this approach we found significant above chance decoding in a region of PHG overlapping with that observed in the original appetitive conditioning decoding analysis (peak voxel *x* = 36, *y* = -18, *z* = -34, *t*_29_ = 3.43, *p_SVC_* = 0.023)(**Fig. 5B-C**). In other words, patterns of PHG activity reflecting expected odor identity during appetitive conditioning were reactivated during aversive conditioning.

**Figure 5.**
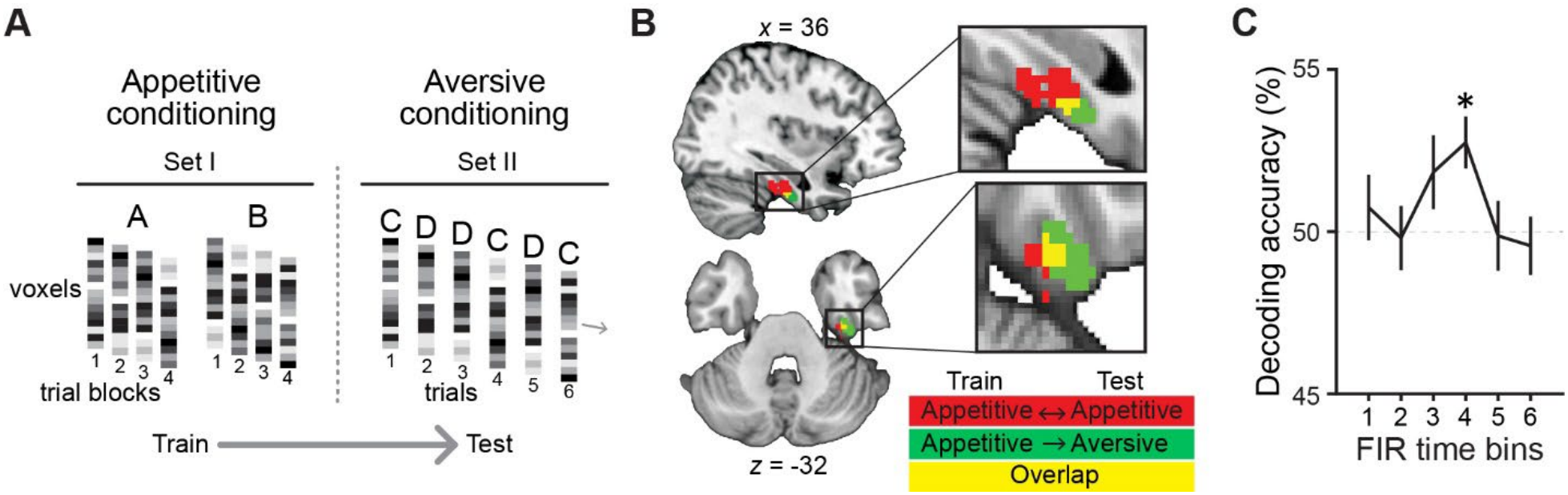
Reactivation of cue-evoked associations in PHG. **(A)** The classifier was trained on patterns corresponding to the four trial blocks of Set I cue-evoked activity in the appetitive conditioning phase and tested on individual trials of Set II cue-evoked patterns in the aversive conditioning phase. **(B)** Significant above-chance decoding was observed in a region of right PHG (green) overlapping (yellow) with the cluster of PHG identified in the appetitive conditioning decoding analysis (red). Clusters displayed at a threshold of *p* < 0.01, uncorrected for multiple comparisons. **(C)** The voxel with peak decoder accuracy in the overlap region specifically demonstrates above chance decoding in the fourth FIR time bin modeled from the onset of cues in the aversive conditioning session. This indicates that cue-evoked odor information was detectable in the expected window of post-cue activity given typical hemodynamic delay of ∼6 seconds for fMRI responses. Error bars depict standard error of the mean. * = *p* < 0.05.

The above findings suggest that right PHG may be involved in the online integration of associatively activated representations with salient outcomes. To further investigate the mechanism by which mental representations could integrate with salient outcomes in the current study we conducted a task-based connectivity analysis with bilateral amygdala, a region known to be critical for aversive learning (Alvarez et al., 2008; Holmes et al., 2013; W. B. Kim & Cho, 2020), as a seed region. We first confirmed with a standard univariate analysis that bilateral amygdala responded to noise during aversive conditioning (left AMG peak voxel: x = -20, y = -6, z = -14, t_29_ = 5.13, p_SVC_ = 0.002; right AMG peak voxel: x = 22, y = -4, z = -14, t_29_ = 4.78, p_SVC_ = 0.004) (**Fig. 6A**). We next utilized the generalized psychophysiological interaction (gPPI) method within the Task-Modulated Functional Connectivity (TMFC) toolbox (Masharipov et al., 2024), with the two cue types (C and D) presented during aversive conditioning as the psychological variables and the time course of activity in bilateral amygdala as the physiological variable. We calculated a subject-level contrast between connectivity during cue C and cue D presentations and then performed a voxel-wise regression of this contrast against behavioral changes in rated odor pleasantness for O+ and O- (i.e., the mediated conditioning effect) and for cues C and D (i.e., the direct conditioning effect).

**Figure 6.**
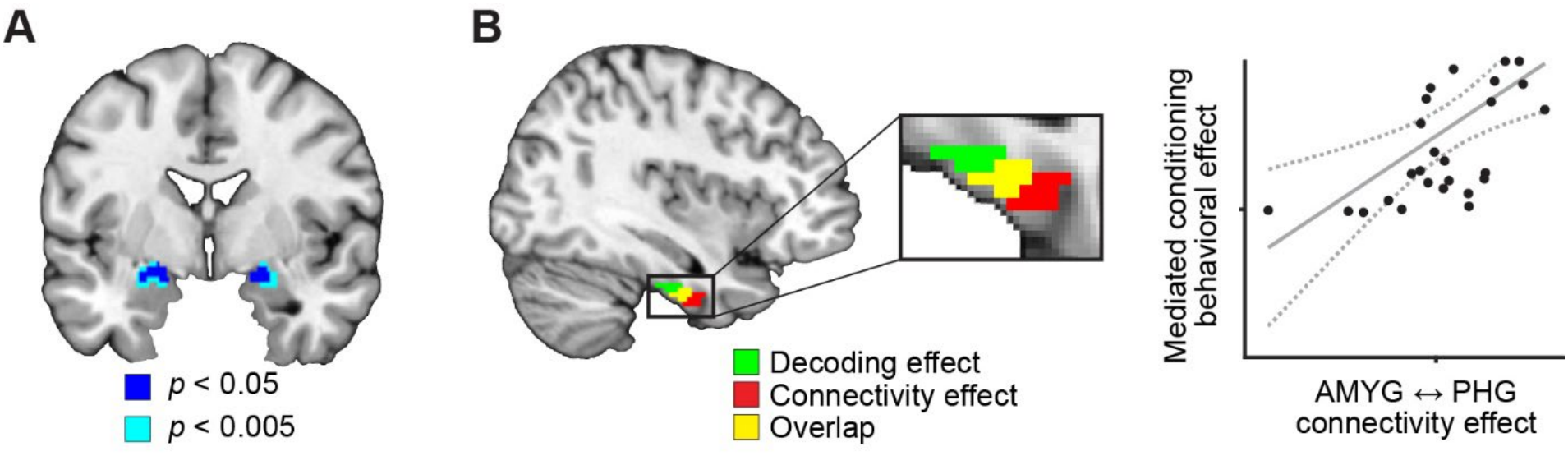
Functional connectivity analysis. (A) The univariate analysis confirmed that bilateral amygdala responded to noise during aversive conditioning. Results are presented at *p* < 0.05 (blue) and *p* < 0.005 (cyan) thresholds, uncorrected for multiple comparisons. (B) Task-based functional connectivity analysis combined with voxel-wise regression against the behavioral mediated conditioning effect revealed a region in PHG (red) that overlaps (yellow) with the PHG region that demonstrates reactivation of cue-evoked odor associations (green). For display, connectivity effects are plotted at *p* < 0.01, uncorrected for multiple comparisons. The scatter plot is shown for illustration purposes only and demonstrates the peak result of each voxel-wise regression analysis within the red clusters. In this plot the black circles are participants, solid gray line is the linear trend line, and dashed lines are 95% confidence bounds.

We found that the behavioral mediated conditioning effect was significantly correlated with the connectivity contrast in a region of right PHG overlapping with the PHG cluster shown to exhibit reactivation of cue-evoked odor identity associations (*x* = 40, *y =* -12, *z =* -38, *t*_29_ = 4.40, *p_SVC_* = 0.018) (**Fig. 6B**). In other words, across participants greater connectivity between amygdala and PHG during cue C presentations (compared to cue D) corresponded to greater tendency to rate the odor previously associated with cue C (O+) as less pleasant after conditioning (compared to O-). This finding suggests that the strength of the physiological link between the PHG region representing associatively activated odor information and the amygdala region responding to the aversive noise determines the extent to which the latent odor information becomes associated with the aversive noise to change behavior.

We did not find a corresponding relationship between changes in visual cue pleasantness and connectivity with amygdala in any portion of the PHG (*p* > 0.01, uncorrected), suggesting that the mechanism is specific for mediated, rather than direct, learning. However, in an exploratory whole-brain voxel-wise regression analysis we found the direct conditioning behavioral effect to be correlated with functional connectivity between bilateral amygdala and a right lateral occipital gyrus (LOG) region in the visual processing pathway (*x* = 50, *y =* -82, *z =* -2, *t*_29_ = 3.87, *p* <0.001, uncorrected). This suggests that across participants greater connectivity between amygdala and LOG corresponded to greater tendency to rate the cue C directly associated with the aversive noise as less pleasant relative to cue D. Taken together with the complementary finding above, these results suggest that direct associations between observable cues and aversive outcomes are supported by connectivity between amygdala and object-level sensory cortex, while representation-mediated associations are supported by connectivity between amygdala and PHG.

## Discussion

The ability to integrate past experiences with current learning is critical for making flexible decisions in dynamic environments. One proposed mechanism by which this occurs is online integration, which posits that mental representations of previously acquired associations can be prospectively integrated with salient events to affect later decision making. Here, we utilized a representation-mediated learning (RML) paradigm in conjunction with fMRI to formally test for neural evidence of online integration in humans. Participants showed a selective decrease in odor pleasantness after the cue previously paired with the odor underwent aversive conditioning, suggesting that an association had formed between the odor and the aversive stimulus. By applying machine learning-based multivoxel classification techniques to fMRI activity patterns evoked by cue presentations during initial appetitive conditioning, we first identified regions in the left OFC and right PHG encoding the identity of expected odor outcome. Critically, when the same cue was presented during the subsequent aversive conditioning phase, the representation of its associated odor was reactivated in the right PHG while participants learned the new association between the cue and the aversive noise. Moreover, stronger functional connectivity between right PHG and bilateral amygdala during aversive conditioning was correlated with the behavioral mediated conditioning effect. Taken together, these findings support the online integration account by demonstrating that the stimulus representation established through prior learning was reactivated during new learning, resulting in a change in behavior towards that stimulus during the later decision-making stage.

The behavioral results of the present study replicate our previous findings using the RML paradigm in healthy humans (Qiao et al., 2023), and are consistent a number of studies using the RML paradigm in rodents (Busquets-Garcia et al., 2018; Dwyer & Killcross, 2006; Fleming et al., 2022; Holland, 1981, 2008; Ioannidou et al., 2021; Talaron et al., 2026). In the typical rodent version of the RML task, after a food-predicting CS is paired with injection of lithium chloride (LiCl), rodents subsequently consume less of that food during the test phase. Variations of this task have demonstrated that the aversion established through CS-LiCl conditioning is specific to the food previously paired with that CS (Holland, 1981; Wheeler et al., 2013), supporting the interpretation that a mental representation of the food is evoked by its cue during aversive conditioning, and this representation acquires an aversive association with the poison. Our behavioral results mirror these findings by showing that both the directly conditioned cue and its previously associated odor demonstrate selective decrease in pleasantness after aversive conditioning

Our neural findings are broadly consistent with studies investigating the neural mechanisms of online integration in rodents. Through lesion and inactivation, previous studies have identified the OFC (Jones et al., 2012; Wang, Howard, et al., 2020) and medial temporal lobe structures such as hippocampus (Busquets-Garcia et al., 2018; Iordanova et al., 2011; Talaron et al., 2026; Wheeler et al., 2013), perirhinal cortex (Holmes et al., 2013; Nicholson & Freeman Jr, 2000; Wong et al., 2019, 2025), and amygdala (Dwyer & Killcross, 2006) as critical substrates supporting the integration of experiences acquired at different times. Of particular note, two recent studies demonstrated that both the intact perirhinal cortex itself and physical connection between perirhinal cortex and amygdala are necessary for rodents to express fear responses in the test phase of sensory preconditioning (Wong et al., 2019, 2025). Critically, the effect of manipulating these substrates was specific to the time of aversive conditioning, suggesting that they actively participate in online integration rather than chaining at the time of the test phase (Holmes, Wong, et al., 2022; Wong et al., 2019, 2025). Here we demonstrate similar results in that initial cue-odor Pavlovian associations were reactivated in right PHG in the subsequent aversive phase, and PHG-amygdala connectivity was predictive of the behavioral mediated conditioning effect.

Other studies in humans have investigated the online integration process using paradigms such as sensory preconditioning (de Vries et al., 2025; Kurth-Nelson et al., 2015; Nicholas et al., 2025; Wimmer & Shohamy, 2012) and associative inference. In associative inference tasks, for example, visual stimuli from discreet categories are typically presented to the participants in pairs (e.g. A-B) as the initial learning phase, followed by a second learning phase where B is further associated with either a novel stimulus or a reward (e.g. B-C) (Schlichting & Preston, 2015). Memory integration is thus operationalized as the ability to infer the indirect association between A and C. Earlier studies collectively showed that activity in MTL regions, including hippocampus and PHG, during the encoding of the second learning phase was predictive of A-C inference accuracy (Schlichting et al., 2014; Schlichting & Preston, 2016; Shohamy & Wagner, 2008; Zeithamova et al., 2012; Zeithamova & Preston, 2010).

More recent studies employing decoding analysis with brain data have further linked A-C inference performance with the reactivation of the categorical information of stimulus A during the encoding of B-C in visual-selective areas as well as memory-related regions such as hippocampus and PHG (Kurth-Nelson et al., 2015; Nicholas et al., 2025; Schüren et al., 2026; Wimmer & Shohamy, 2012; Zeithamova et al., 2012). Notably, Nicholas et al. (2025) characterized fast and accurate responses to indirect associations as the behavioral evidence for online integration and found that the reactivation of categorical information of stimulus A was positively correlated with the inference accuracy and negatively correlated with response time. These findings are consistent with the online integration account of memory integration, highlighting the role of MTL in binding previously learned information with current events. The present study extends this literature in two main ways. First, unlike associative inference task that explicitly assess participants’ ability to infer the indirect association, the present RML paradigm did not require participants to identify such relationships. Yet the selective decrease in pleasantness of the mediated conditioned odor suggested that prior acquired association could be integrated into new learning without explicit or instructed recall. More importantly, the study design enabled us to demonstrate that through associative learning, a visual cue gained the ability to evoke the representation of its specific previously paired odor, and when the same cue entered into new learning, such odor representation was reactivated and entered into new learning, separating the higher-level identity representation with the actual sensation.

A notable aspect of our experiment design is that we used an aversive unconditioned stimulus in the second phase of learning. A complete review of sensory preconditioning and mediated conditioning studies with respect to the valence of phase two unconditioned stimuli is beyond the scope of this discussion. However, there is some evidence that the memory integration mechanism and its corresponding neural substrates may depend on whether the salient event is appetitive or aversive (Holmes, Fam, et al., 2022). For example, the role of OFC in integrating S2-S1 and S1-appetitive US at the time of testing has been implicated in both human and rodent studies (Jones et al., 2012; Sadacca et al., 2018; Wang, Howard, et al., 2020; Wang, Schoenbaum, et al., 2020). On the other hand, rodent studies with aversive conditioning protocol have identified regions such as perirhinal cortex (Wong et al., 2019), basolateral amygdala (Dwyer & Killcross, 2006) and dorsal hippocampus (Wheeler et al., 2013) playing important roles in integrating S2-S1 and S1-US during stage 2. Given that the majority of sensory preconditioning studies have used appetitive rewards (Kurth-Nelson et al., 2015; Nicholas et al., 2025; Wang, Howard, et al., 2020; Wang, Schoenbaum, et al., 2020; Wimmer & Shohamy, 2012), and to our knowledge no human neuroimaging study has tested online integration using aversive outcomes, our study provides novel evidence for a mechanism by which mental representations can integration with aversive outcomes in the absence of physical presence of the represented stimuli themselves.

One limitation of our study is that we did not acquire fMRI data during the post-conditioning rating task to indicate whether neural processes previously shown to be indicative of chaining were engaged at this phase, as has been shown in previous studies (Nicholas et al., 2025; Wang, Schoenbaum, et al., 2020). Given that participants rated the odors and symbols only twice each before and after aversive conditioning, neuroimaging acquired during this very short session would be insufficient for our decoding analysis approach. Nevertheless, we note that any post-learning measurement of the potential effects of mediated conditioning could in principle introduce the opportunity for a chaining process to be engaged. Thus, even the observation of chaining does not preclude the influence of an online integration process that has taken place. In our view, definitive evidence for a causal relationship between the neural process that looks like online integration in the brain and subsequent effects on behavior would have to involve manipulation of those processes during the presumed online integration period, as has been done in rodents (Wong et al., 2019, 2025). Future studies implementing medial temporal-lobe targeted non-invasive stimulation applied immediately before or during phase 2 learning may help to establish such causal relationships.

The observation of neural evidence supporting online integration in an RML task contributes to the understanding the memory integration processes more broadly. Interestingly, the RML task has been predominantly used in rodents to test for deficits in preclinical models of psychosis. More specifically, rodent models of the positive symptoms of schizophrenia such as hallucinations and delusions, and animals that have been administered psychotomimetic agents such as ketamine and cannabis, exhibit exaggerated behavioral effects in the RML paradigm (Busquets-Garcia et al., 2017; Fleming et al., 2022; H. Kim & Koh, 2016; Koh et al., 2018; McDannald et al., 2011). Therefore, it is reasonable to speculate that such effects might be exaggerated in humans who regularly experience hallucinations, including those diagnosed with psychotic illness. By identifying brain regions involved in the mediated learning process, future studies could use non-invasive stimulation to target these regions with the ultimate aim of reducing the propensity for hallucinations in those who seek treatment.

## Methods

### Participants

Thirty-one healthy participants (*M_age_* = 26.39, *SD* = 4.56, *N_females_* = 18) were recruited from the greater Boston area to participate in this study. All participants were right-handed, non-smokers, and self-reported to not have hearing or smelling impairments. One participant was excluded from all analysis due to odor desensitization during the second half of the study. All results presented here are from the 30 remaining participants.

### Odor stimuli and presentation

Eight food odors were used in this study as the appetitive stimuli. Seven of the eight odors were acquired from The Flaming Candle (Hiram, Georgia), including berry cheesecake, cherry, cinnamon bun, chocolate, apple, fruit punch, and popcorn. The almond odor was almond extract from McCormick (Baltimore, Maryland). During the experiment, odors were delivered to the participants by using a custom-built olfactometer that directs medical-grade room air through the headspace of glass bottles containing approximately 2 mL of liquid odorants. Using custom MATLAB (MathWorks, Natick, Massachusetts) scripts, the olfactometer was programmed to switch between unodorized and odorized air with precise timing. To avoid somatosensory stimulation in the nose and the accumulation of odors in the system, a constant airflow rate of 3.5 L/min was maintained throughout the experiment, and odorized air was mixed into the unodorized air stream without a change in total flow. In this system, air converged on a single Teflon tube with a Y-shaped connector at the end. The Y-shaped connector was taped under the participants’ noses so that the odor will be delivered to both nostrils.

### Experimental design

The experiment consisted of a single in-person session that took place at the Athinoula A. Martinos Center for Biomedical Imaging. Participants were instructed to arrive in a hungry state, having fasted for at least 4 hr prior to testing. Once in the scanner, participants were instructed to complete a series of tasks using the MRI compatible button box. Task instructions and visual stimuli were presented on a monitor viewable by the participant while they lie in the scanner via a mirror affixed to the top of the head coil. Auditory stimuli were delivered using an MR-compatible earphone system (Sensimetrics, Malden, MA), which also served as ear protection. Subjects were compensated with $25 per hour of fMRI scanning and received $25 reimbursement for travel.

### Stimulus Selection and Ratings

Four visual symbols were randomly selected independently for each participant from a set of 16 candidate symbols from the Agathodaimon font. For the first task of the in-person session, participants rated the pleasantness of the eight food odors on a visual analog scale (anchors “extremely unpleasant” and “extremely pleasant”). Based on visual inspection of the ratings by the experimenter, two odors were selected such that they were both rated as pleasant and matched as closely as possible. The two selected odors were then used as the odor stimuli for the rest of the tasks. Participants then provided ratings of the intensity (anchors “extremely weak” and “extremely intense”) and familiarity (anchors “extremely unfamiliar” and “extremely familiar”) of the two selected odors.

### Representation-Mediated Learning Task

Similar to our previous study (Qiao et al., 2023), this RML task consisted of an appetitive conditioning phase and an aversive conditioning phase, with pleasantness ratings of the visual symbols and odors before and after the aversive conditioning phase. The appetitive conditioning phase had eight separate blocks, grouped into two sets based on symbol-odor pairings. During the first four blocks (Set I), participants learned the association between two visual symbols (A & B) and the two odors (O+ & O-). In the second four blocks (Set II), participants learned the association between the other two visual symbols (C & D) and the same odors. At the beginning of each set, participants received symbol-odor pairings three times each and were told to remember the association for the following blocks. On each trial, one of the two symbols from the set was presented on the screen, followed by two odor options. Participants were asked to choose the odor that was paired with the symbol. After the choice was made, participants were cued to make a sniff to receive the correct odor. Each block consisted of 16 trials in pseudorandom order, with eight trials for each symbol-odor pairing and each pairing did not repeat three times consecutively. Participants were encouraged to make as many correct predictions as possible, and the number of correct/incorrect predictions made was revealed after each block.

Once the participants finished Set I and Set II of the appetitive conditioning, they rated the pleasantness of visual symbols from Set II and the two odors. The aversive conditioning phase proceeded in one block of 40 trials. The two visual symbols from Set II were used, with one symbol (C) being paired with a loud white noise burst half of the time, and the other symbol (D) being paired with no noise. The corresponding O+ and O− designations for odors refer to the visual cue with which they were paired in the appetitive conditioning session. For aversive conditioning, participants were told they would see the Set II symbols from the previous task and occasionally hear loud noises. They were instructed to remember the symbol-noise association. Trials were evenly split by cue type, with 10 trials of C paired with noise, 10 trials of C without noise and 20 trials of D without noise. The trials were also pseudorandomized such that one symbol would not appear three times consecutively. After aversive conditioning, participants again provided pleasantness ratings for the odors and visual symbols from Set II and reported which symbol was paired with the loud noise.

### fMRI data acquisition

MRI acquisition was performed on a Siemens 3T PRISMA system equipped with a 64-channel head-neck coil (Siemens, Erlangen, Germany) available at the Martinos Center. For resting state fMRI, echo-planar imaging (EPI) volumes were acquired with a parallel imaging sequence with the following parameters: repetition time, 2 s; echo time, 22 ms; flip angle, 80°; multi-band acceleration factor, 2; slice thickness, 2 mm, no gap; number of slices, 58; interleaved slice acquisition order; matrix size, 104 × 96 voxels; field of view 208 mm x 192 mm. The functional scanning window was tilted ∼30° from axial to minimize susceptibility artifacts in OFC. Each run of appetitive conditioning consisted of 138 EPI volumes covering all but the dorsal portion of the parietal lobes. The aversive conditioning consisted of 335 EPI volumes with the same coverage. To aid in co-registration and normalization of the functional scans, we also acquired ten EPI volumes for each participant covering the entire brain, with the same parameters as described above except 95 slices and a repetition time of 5.25 s. A 1 mm isotropic T1-weighted structural scan was also acquired for each participant. This image was used for spatial normalization.

### Sniff recording and analysis

Throughout the scanning session, breathing activity was measured using a respiratory effort band (BIOPAC Systems) affixed around the participant’s torso and recorded using PowerLab equipment (ADInstruments) with a sampling rate of 1 kHz. Breathing traces for each fMRI run were smoothed using a moving window spanning 500 ms and were included as a nuisance regressor in statistical modeling of the fMRI data.

For each trial, we consider the onset of sniff cue as the starting point of inhalation. The breathing trace of a single trial includes 1 s before and 4 s after the sniff cue onset. The data of each trial was adjusted by subtracting the average signal value before sniff cue onset to minimize the baseline differences. The sniff peak was calculated as the maximum signal amplitude in the 4 s after the sniff cue minus the signal amplitude at the time of sniff cue. Sniff duration was calculated as the time from sniff cue to sniff peak. Peak and duration were averaged across trials and blocks and submitted to paired t-tests for hypothesis testing.

### fMRI data preprocessing

All image preprocessing and general linear modeling was done using SPM25 software (www.fil.ion.ucl.ac.uk/spm/). To correct for head motion during scanning, for each subject, all functional images within each run were aligned to the first acquired image. The 10 whole-brain EPIs were motion corrected, averaged, and coregistered to the T1 structural image. The functional EPI time series for each run was averaged and coregistered to the mean whole-brain EPI. Spatial normalization was performed by normalizing the T1-weighted structural image to the MNI (Montreal Neurological Institute) EPI template volume. The resulting normalized volumes were spatially smoothed minimally with a 2 × 2 × 2 mm full-width half-maximum Gaussian kernel. For connectivity analysis, an additional 6 × 6 × 6 mm full-width half-maximum Gaussian kernel was applied to the normalized volumes for spatial smoothing.

Nuisance regressors for multivariate modeling included the following: the breathing trace, the six motion parameters calculated during realignment, the derivatives of each motion parameter, one regressor for the absolute signal difference between even and odd slices (to account for signal caused by within-scan motion), and the derivative of this signal. Additional regressors were included as needed to model individual volumes that exhibited strong head motion.

### Multivoxel pattern analysis for odor expectation during appetitive conditioning

We implemented a searchlight-based decoding approach combined with a linear kernel support vector machine (SVM) to test for information in fMRI activity patterns without potential biases attributable to voxel selection. To estimate neural responses related to the representation of the upcoming odor during the appetitive conditioning phase, we first constructed subject-level event-related GLM’s using finite impulse response (FIR) functions. Within each block, trials were first grouped by symbol-odor pairings, then modeled by six time bins locked to the onset of the symbol. The final design matrix had 12 regressors (six for each symbol) per block (96 regressors in total). The nuisance regressors for each block were concatenated. Participant-level BOLD activity was estimated by concatenating the BOLD time series for all eight blocks together and fitting a generalized linear mixed model per participant. To account for typical hemodynamic lag (4 - 6 s) and the variance in the cue display duration (4 - 6 s), we consider the brain activity during cue display as the mean of bin 3, 4, and 5 for each symbol (corresponding to 6, 8, and 10 s after symbol onset).

The center of searchlight spheres was constrained by an OFC-MTL gray matter mask, including the entire orbitofrontal cortex, bilateral hippocampus, parahippocampal gyrus, amygdala and fusiform gyrus. Regions included in the mask were specified using the Automated Anatomical Labelling (AAL) atlas 3 (Rolls et al., 2020). The gray matter voxels were specified inclusively masking functional volumes with the gray matter probability map provided by SPM, thresholded at 0.1. Within a given searchlight sphere (radius of ∼5 voxels), we extracted patterns of parameter estimates, averaged across bin 3, 4 and 5, for each symbol in each run. We used a twofold cross-validation strategy for SVM decoding, using Set I symbols as training set, Set II symbols as testing set and vice versa. The decoding accuracy maps were spatially smoothed with a 6 × 6 × 6 mm full-width half-maximum Gaussian kernel before submitting to the group-level statistical testing against chance (50%). The test results were adjusted with the AAL regions for small volume comparison.

### Multivoxel pattern analysis for odor expectation during aversive conditioning

Similar to appetitive conditioning, the subject-level event-related GLM for aversive conditioning was also constructed using the FIR approach. However, during the aversive conditioning, participants were instructed to learn new associations between symbols from previous appetitive conditioning and loud noise. The aversive conditioning task might serve as an extinction phase for the previous symbol-odor association, as participants would see the same symbol and receive not the expected odor but the noise. Therefore, to capture the potential drift in expectation, each trial from the aversive conditioning was modeled independently, with six time bins locked to the onset of the symbol, one additional regressor to account for the onset of all other trials, and other nuisance regressors.

The searchlight SVM decoding analysis was conducted using the sphere and mask set-up same as the within-task appetitive conditioning decoding. To test for reactivation of patterns of activity that resembled expectation of a specific odor, the SVM model was trained on the average parameter estimate of bin 3, 4, and 5 from appetitive conditioning Set I, and tested on the parameter estimate for each bin from each trial of the aversive conditioning. The decoding accuracy brain map for each bin was then smoothed using the same parameters described above and then compared with the accuracy map for appetitive conditioning to locate voxels that showed higher than chance accuracy for both analyses. At the group-level, the overlapping voxels were further tested against chance, with small volume correction for the cluster from within-task decoding for appetitive conditioning.

### Functional connectivity analysis

We conducted a generalized psychophysiological interaction (gPPI) analysis using the TMFC toolbox (Masharipov et al., 2024) to test for task-related changes in connectivity between the bilateral amygdala and the rest of the brain during aversive conditioning. We first specified the first-level GLM with normalized, smoothed functional volumes as the data, and the onset time for cue C and D as well as the onset time for the noise as task-related regressors. We then specified subject-level PPI models using the onset time for cue C and D as the two psychological factors, and the first eigenvariate of the seed region activation as the physiological factor. The differences in the estimated connectivity between cue C and D were then regressed against the selective decrease in odor pleasantness ratings and symbol pleasantness ratings to test whether the change in connectivity from bilateral amygdala could predict the task behavior.

### Statistical Analysis

Statistical analysis was performed in MATLAB. Repeated measures ANOVA was used to analyze changes in ratings for symbols and odors before and after aversive conditioning. Planned comparison between ratings before and after aversive conditioning were tested using paired t-tests. Pearson correlation was used to test relationships between variables.

## Acknowledgements

We would like to thank Thorsten Kahnt for providing helpful comments on this manuscript.

